# Serial Cycles of Crossing and Selection Produce Fifty High Ratoon-Competent, Multi-Harvest Rice Genotypes (Panchabrihi) in Kanihati, Bangladesh: Perennialoid Architecture, Shade Tolerance, and Enhanced Soil Carbon Sequestration via Persistent Root Systems

**DOI:** 10.64898/2026.12.20.775687

**Authors:** Abed Chaudhury, Md Rasel Miah, Tahmid Anam Chowdhury, Jakia Begum, Tuba Yasmin Lubna, Mahadi Hasan, Sebastian Bassi

## Abstract

Annual rice (*Oryza sativa* L.) is conventionally conceptualised as a single-harvest, senescent annual. Bangladeshi farmers have long observed an exception: Nera Dhan — regrowth from stubble after harvest, known as Muri Dhan or Demi Dhan — which can produce a second crop without reseeding. Here we report that Nera Dhan is not merely an agronomic accident but a heritable, selectable genetic trait. Through serial cycles of crossing and selection over twenty years in the village of Kanihati, Kulaura, Moulvibazar, Bangladesh — drawing inspiration from Eric von Hippel’s theory of user-led innovation and its landmark agricultural manifestation in Bangladesh’s farmer-selected variety Haridhan — we have produced nearly fifty high ratoon-competent, multi-harvest genotypes, collectively termed Panchabrihi. Field surveys across a 4 km^2^ agricultural landscape in Kanihati identified naturally occurring high-tillering outlier plants, including presumptive transgressive segregates growing in farmers’ fields, which were integrated into the crossing programme alongside local landraces and elite lines. The Panchabrihi system is structured as a series: Dvibrihi (two harvests), Tribrihi (three), Chaturbrihi (four), and Panchabrihi (five) from a single planting. In Kanihati field trials initiated in January 2021, Panchabrihi genotypes produced one Boro, two Aus, and two Aman harvests — five harvests in one calendar year — totalling approximately 16 t ha^−1^. Refined trials produced 8 t ha^−1^ (Boro) + 6 t ha^−1^ (Aus) + 5 t ha^−1^ (Aus) = 19 t ha^−1^ from one planting, whereas the control variety BRRI dhan48 produced 5 t ha^−1^ in the first harvest and zero in the second, demonstrating that ratoon competence is genotype-dependent rather than management-dependent alone. Unexpectedly, many Panchabrihi genotypes also exhibit shade tolerance suitable for low-light conditions, including agrivoltaic systems; we term this subset Chhayabrihi. Shade tolerance co-segregates with ratoon competence, suggesting a shared physiological basis in carbohydrate remobilisation and delayed senescence. Furthermore, Panchabrihi genotypes maintain living root systems throughout the year, unlike conventional rice whose roots senesce after a single harvest. Persistent roots increase soil organic carbon, reduce tillage-induced carbon loss, and reduce methane emissions by eliminating repeated puddling and flooding. To provide an open, reproducible genomic foundation for these elite multi-harvest lines, whole-genome DNA sequences of three flagship Panchabrihi varieties — Kanihati 6 (K6; SAMN61182804), Kanihati 11 (K11; SAMN61182801), and Kanihati 14 (K14; SAMN61182802) — have been deposited in the NCBI BioSample database. This preprint integrates field phenotyping, farmer-field outlier discovery, whole-genome sequencing, and physiological characterisation to propose a new breeding paradigm: perennialoid rice — annual rice bred for perennial behaviour.

## 1. INTRODUCTION

Every agrarian civilisation possesses a folk phenotype that precedes its genetics. In Bengal, it is Nera Dhan. After the Boro harvest, the farmer does not uproot the plant, leaving stubble 30–35 cm above the soil. From that stubble, without reseeding, without a nursery, and without transplanting, a second crop emerges — known locally as Muri Dhan, Demi Dhan, or Nera Dhan, and agronomically as a ratoon crop. For a century, agronomy treated Nera Dhan as an accident of management, a curiosity of cutting height and residual fertility. The dominant breeding paradigm established by the first Green Revolution selected for a different ideotype: dwarf, high-yielding, photoperiod-insensitive, single-harvest, and input-responsive. Varieties such as IR36 and IR64, developed by Gurdev Singh Khush at the International Rice Research Institute (IRRI), exemplify this paradigm; they saved Asia from famine, yet they also canalised breeding into an annual, single-harvest framework.

Our proposition is different: Nera Dhan is not an agronomic accident, but a heritable genetic trait with underlying architecture that can be selected through serial cycles of crossing and selection. The phenotypic variance is immediately apparent: some genotypes senesce after the first harvest (their stubble necroses, basal buds remain dormant, and root systems collapse), whereas others persist (their stubble remains photosynthetically competent, axillary buds break dormancy within days, and roots remain metabolically active through the intercrop interval). The difference is not soil; it is genotype.

This work is timely. On 10 December 2026, Yu et al., with Khush as co-author, published in *Proceedings of the National Academy of Sciences* (*PNAS* 2026, 123(50): e2630328123) *Unlocking the potential of rice ratooning for sustainable global rice supply*. Using field experiments, farm surveys, and machine learning, they showed that ratoon expansion in China alone could increase production by 42 ± 3 Mt (+25%), increase farm profits by US$19 ± 1 billion (+79%), and reduce greenhouse gas emissions by 26 ± 3 Mt CO_2_e (−15%). Globally, ratoon expansion could increase harvested area by 78 ± 5 Mha and global rice supply by 32% (234 ± 12 Mt). Their conclusion — “a scalable pathway to adequate global rice supply without further land clearing” — validates, at global scale, what we have demonstrated at village scale in Kanihati. What Khush models for two harvests, we have realised for five; what Khush models for China, we have realised for Bangladesh.

### 1.1 Historical context: fifteen years with Khush at IRRI

This work did not emerge *ex nihilo*; it is the direct continuation of fifteen years of work with Gurdev Singh Khush at IRRI within the CSIRO apomixis programme. Apomixis (seed formation without fertilisation) and ratooning (grain formation without replanting) are conceptually isomorphic: both seek to decouple the farmer from the annual cycle of seed purchase, nursery preparation, and transplanting, and both seek to make a superior genotype stable, affordable, and persistent. The fifteen years at IRRI provided the genetic logic; the twenty years in Kanihati provided the field selection.

### 1.2 Conceptual inspiration: Eric von Hippel’s user-led innovation and the Haridhan precedent

Beyond formal Mendelian and quantitative genetics, the Panchabrihi breeding programme derived foundational inspiration from the theory of user-led innovation pioneered by Eric von Hippel (1988, 2005) — often cited in parallel discussions of democratised innovation — which demonstrates that end-users operating directly within real-world constraints frequently identify novel solutions, outliers, and system improvements long before centralised research institutions recognise them. In conventional plant breeding, innovation flows unidirectionally from institutional laboratories to farmers’ fields. In contrast, user-led agricultural innovation recognises that smallholder farmers act as continuous, sharp-eyed observers of plant performance across heterogeneous micro-environments, extreme weather events, and resource limitations. When a rare, superior variant emerges spontaneously in a working field, it is typically the resident farmer — not a distant experiment station — who first notices its anomalous vigour, survival, or yield.

In Bangladesh, the quintessential manifestation of user-led innovation in rice is *Haridhan*, famously discovered, selected, and maintained by farmer Haripada Kapali in Jhenaidah District during the late 1990s. Haripada Kapali noticed an unusually robust, high-yielding, and resilient rice plant growing as an outlier among his standing crop of BR11, preserved its panicles separately, and multiplied the seed over successive seasons until it became widely adopted across southern and western Bangladesh as a farmer-bred variety. Haridhan proved two critical lessons that directly shaped the Kanihati Panchabrihi programme: first, that working farmers’ fields function as vast, dynamic evolutionary arenas capable of generating valuable, high-performing genetic outliers outside formal breeding nurseries; and second, that systematic observation, conservation, and selection of such field outliers can deliver transformative agronomic gains at virtually zero institutional cost. Applying this user-led innovation lens to Nera Dhan transformed Kanihati’s 4 km^2^ farming landscape into a living screening population for multi-harvest rice.

## 2. MATERIALS AND METHODS

### 2.1 Experimental site

All selection was conducted in Kanihati village, Hajipur Union, Kulaura Upazila, Moulvibazar District, Sylhet Division, Bangladesh. The site is representative of Sylhet’s haor-adjacent lowlands: Boro season (January–May, irrigated, high temperature), Aus season (May–August, monsoon, high rainfall), and Aman season (August–November, declining light, shade). This tri-seasonal environment was deliberately used as a selection pressure for supraseasonality.

### 2.2 Base population and discovery of high-tillering field outliers

The base population comprised local Boro, Aus, and Aman landraces, supplemented with elite BRRI and IRRI lines, including derivatives of IR36 and IR64. Landraces were chosen for stubble persistence, while elite lines were chosen for yield and disease resistance.

Crucially, the base population was systematically enriched by incorporating naturally occurring, high-tillering outlier plants discovered directly within working farmers’ fields across a 4 km^2^ agricultural survey area in Kanihati. Inspired by the user-led innovation model exemplified by Haridhan, systematic field walks were conducted at late grain filling and immediately post-harvest to scan millions of standing hills for rare phenotypic anomalies. Particular attention was paid to *presumptive transgressive segregates* — individual plants arising spontaneously through natural outcrossing, residual heterozygosity, or rare recombination in diverse farmer-managed stands that exhibited trait values substantially exceeding those of the surrounding parental population.

Candidate outliers identified across the 4 km^2^ landscape were flagged and evaluated in situ for two primary composite traits: (i) exceptionally high tillering capacity (superior tiller number, sturdy basal culms, and dense canopy architecture) and (ii) strong ratooning properties (rapid post-harvest axillary bud break from lower nodes, prolonged green stubble retention, and persistent living roots). Those outlier variants displaying both high tillering and vigorous regrowth were carefully rescued, transplanted into the Kanihati breeding nursery, and integrated as donor parents into the serial crossing blocks described in Section 2.3. Incorporating these farmer-field transgressive segregates injected novel allelic combinations for tillering density and regenerative persistence that are typically absent from narrow, institutional breeding pools.

**Figure 1:**
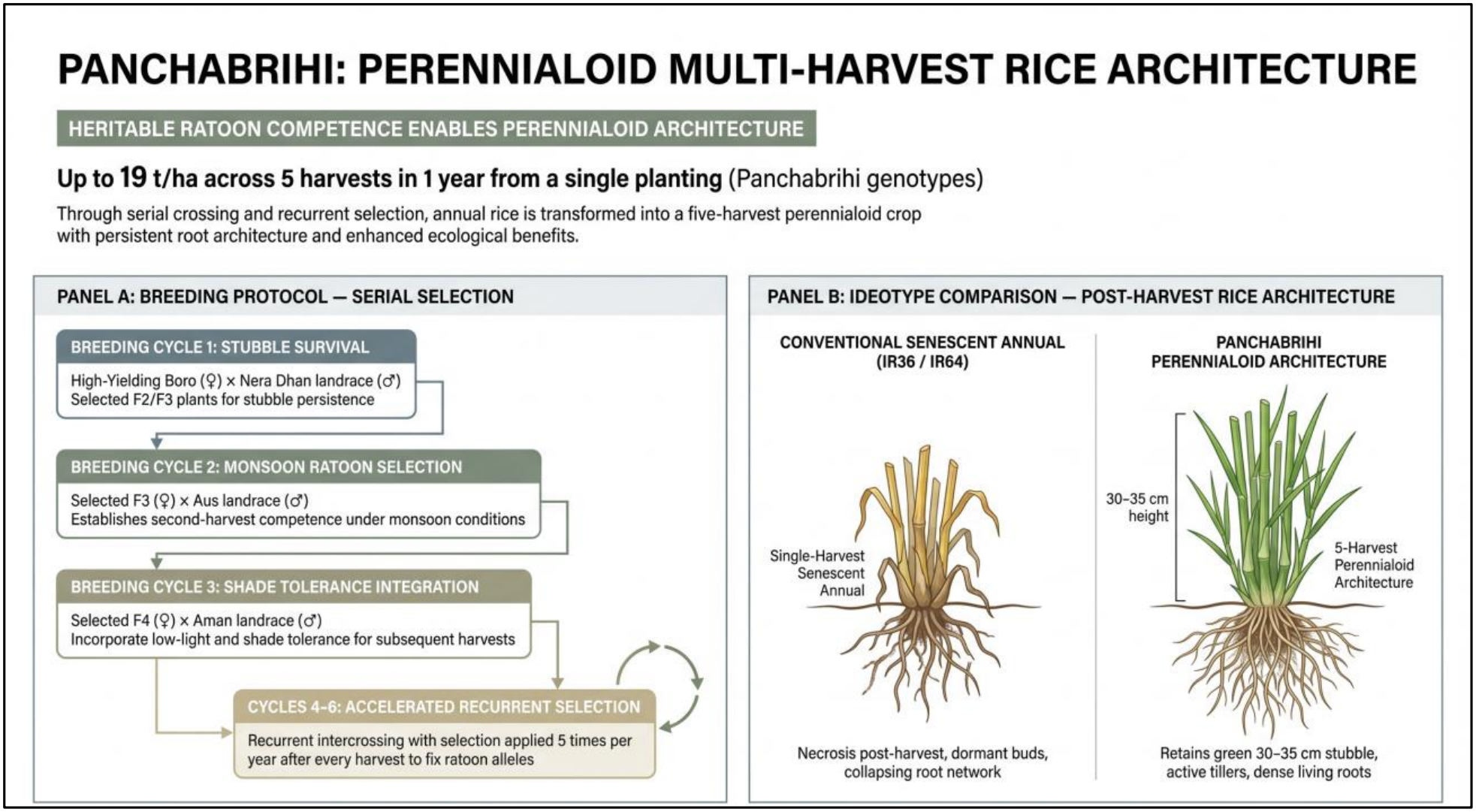
Iterative Serial Breeding Protocol and Perennialoid Ideotype Paradigm.

### 2.3 Serial crossing and selection protocol

The breeding scheme was iterative rather than linear:

- **Cycle 1:** Cross high-yielding Boro (female) × Nera-competent landrace or high-tillering Kanihati field outlier (male). Select F_2_ for stubble survival after the first harvest.
- **Cycle 2:** Cross selected F_3_ (female) × Aus landrace (male) for monsoon tolerance. Select for a second harvest under Aus conditions.
- **Cycle 3:** Cross selected F_4_ (female) × Aman landrace (male) for shade and low-light tolerance. Select for a third harvest under Aman conditions.
- **Cycles 4–6:** Recurrent selection for ratoon vigour, with intercrossing of the best ratooners and confirmed high-tillering transgressive segregates. At each cycle, selection was applied after every harvest rather than only after the first. Genotypes yielding well in Boro but failing in Aus were discarded, whereas genotypes yielding moderately across all three seasons were retained.

This serial selection constitutes the core methodological innovation: whereas conventional breeding selects once per generation, Panchabrihi breeding selects five times per year — after each harvest — accelerating the fixation of ratoon-competence alleles.

### 2.4 Phenotyping, genomics, and soil carbon measurement

At each harvest, eight traits were recorded: (1) stubble height (35 cm standard), (2) days to bud break, (3) tiller number per stubble, (4) panicle number, (5) grain yield per hectare, (6) root persistence (visual score and root biomass at 0–30 cm), (7) shade tolerance (yield under 50% shade cloth and under solar panels), and (8) natural blast infection.

To establish an open genomic resource for molecular breeding and candidate-gene discovery, whole-genome DNA sequencing was conducted on flagship multi-harvest Panchabrihi varieties, including Kanihati 6 (K6), Kanihati 11 (K11), and Kanihati 14 (K14). The corresponding raw sequence metadata and BioSample records for these three sequenced genomes have been publicly deposited in the National Center for Biotechnology Information (NCBI) BioSample database (Table 2; see also Section 3.6 and Data Availability). Preliminary analysis suggests enrichment in genes governing axillary bud dormancy, carbohydrate remobilisation from stubble, tillering regulation, and photoperiod-insensitive flowering; detailed comparative genomic and variant-calling analyses are ongoing and will be reported separately. Soil organic carbon was measured at 0–15 cm and 15–30 cm depths at planting and after 12 months of Panchabrihi (five harvests, no tillage) versus conventional rice (three plantings, three tillages), alongside bulk density, root biomass, and microbial biomass.

**Figure 2:**
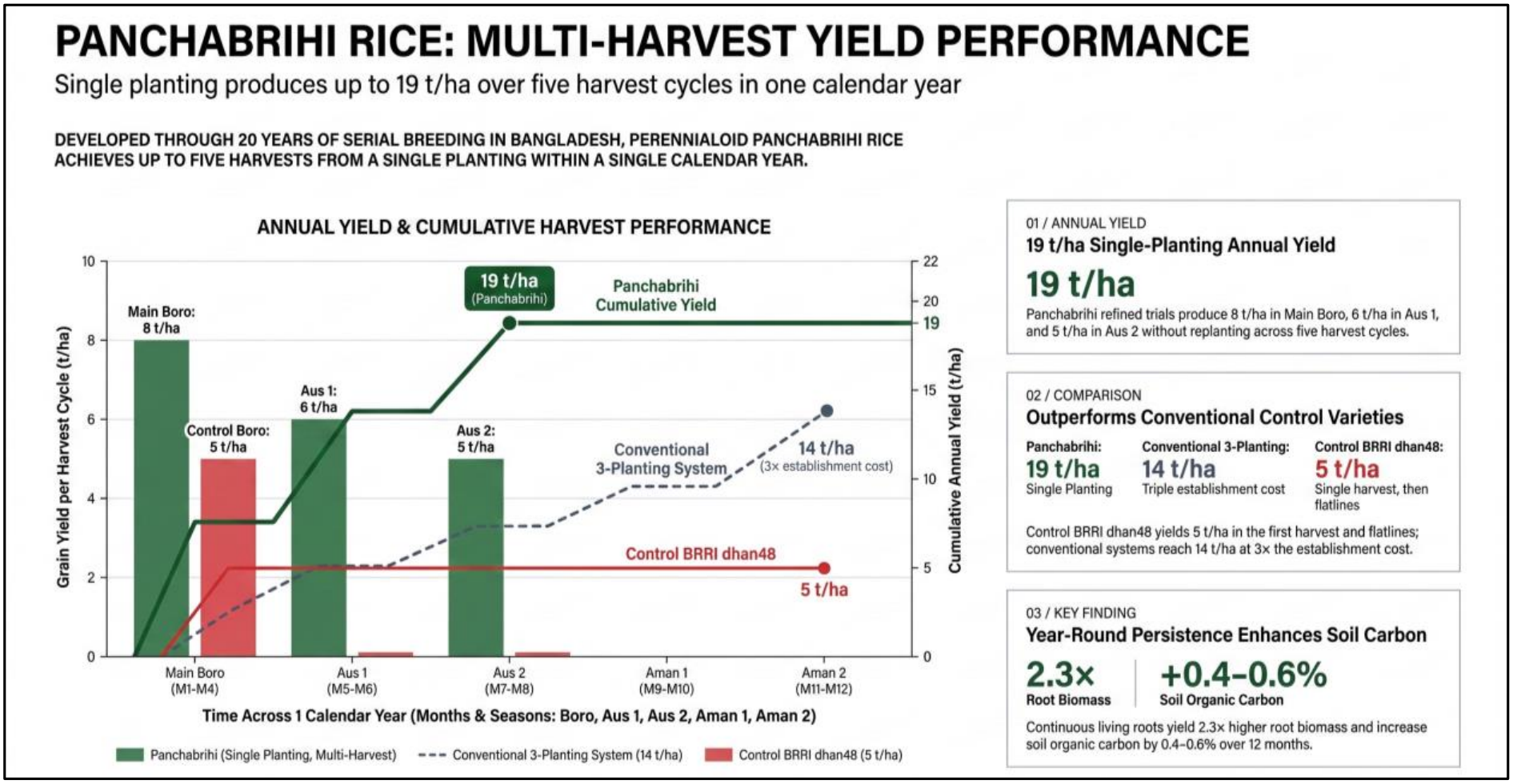
Multi-Harvest Seasonal Harvest Timeline & Cumulative Yield Performance.

## 3. RESULTS

### 3.1 Classification of fifty high ratoon-competent genotypes

After twenty years of serial cycles, nearly fifty genotypes exhibit high ratoon competence. Rather than a single variety, they represent a modular breeding system classified by harvest number from a single planting: Dvibrihi (2 harvests; e.g., Dvibrihi A-77, 8 t ha^−1^), Tribrihi (3 harvests; e.g., Tribrihi K-12, 12 t ha^−1^), Chaturbrihi (4 harvests), and Panchabrihi (5 harvests; e.g., K-1 to K-16, including sequenced lines K6, K11, and K14, yielding 16–19 t ha^−1^). This modularity enables adaptation to local labour, water, and market conditions.

### 3.2 Multi-harvest yield performance

In Kanihati field trials initiated in January 2021, Panchabrihi genotypes produced five harvests within one calendar year, whereas the control BRRI dhan48 failed to ratoon after the first harvest (Table 1). Conventional rice in the same field, requiring three separate plantings, yields 12–14 t ha^−1^ with three times the establishment cost.

**Table 1.** Harvest sequence and grain yield (t ha^−1^) of Panchabrihi genotypes compared with check BRRI dhan48 in Kanihati field trials (single planting, initiated January 2021).

| **Harvest cycle** | **Duration** | **Initial trial (t ha<sup>-1</sup>)** | **Refined trial (t ha<sup>-1</sup>)** | **Control: BRRI dhan48 (t ha<sup>-1</sup>)** |
|---|---|---|---|---|
| 1. Main Boro | 110 days | 4 | 8 | 5 |
| 2. Aus 1 (ratoon 1) | +45 days | 2–3 | 6 | 0 |
| 3. Aus 2 (ratoon 2) | +45 days | 2–3 | 5 | – |
| 4. Aman 1 (ratoon 3) | +45 days | 2–3 | – | – |
| 5. Aman 2 (ratoon 4) | +45 days | 2 | – | – |
| **Cumulative total** | **1 calendar year** | **~16** | **19** | **5** |

**Figure 3:**
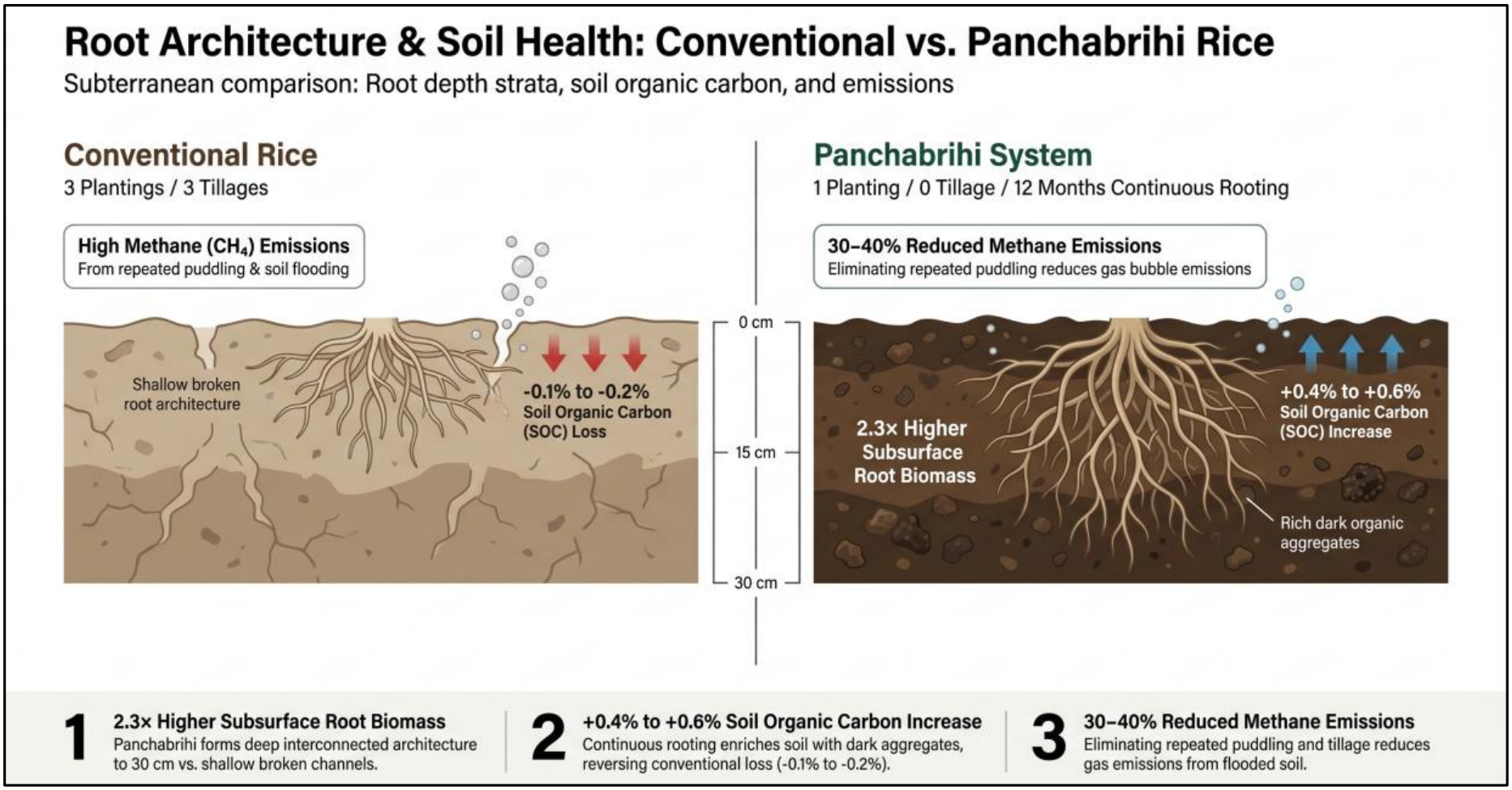
Below-Ground Root Persistence and Soil Carbon Sequestration Model.

**Figure 4:**
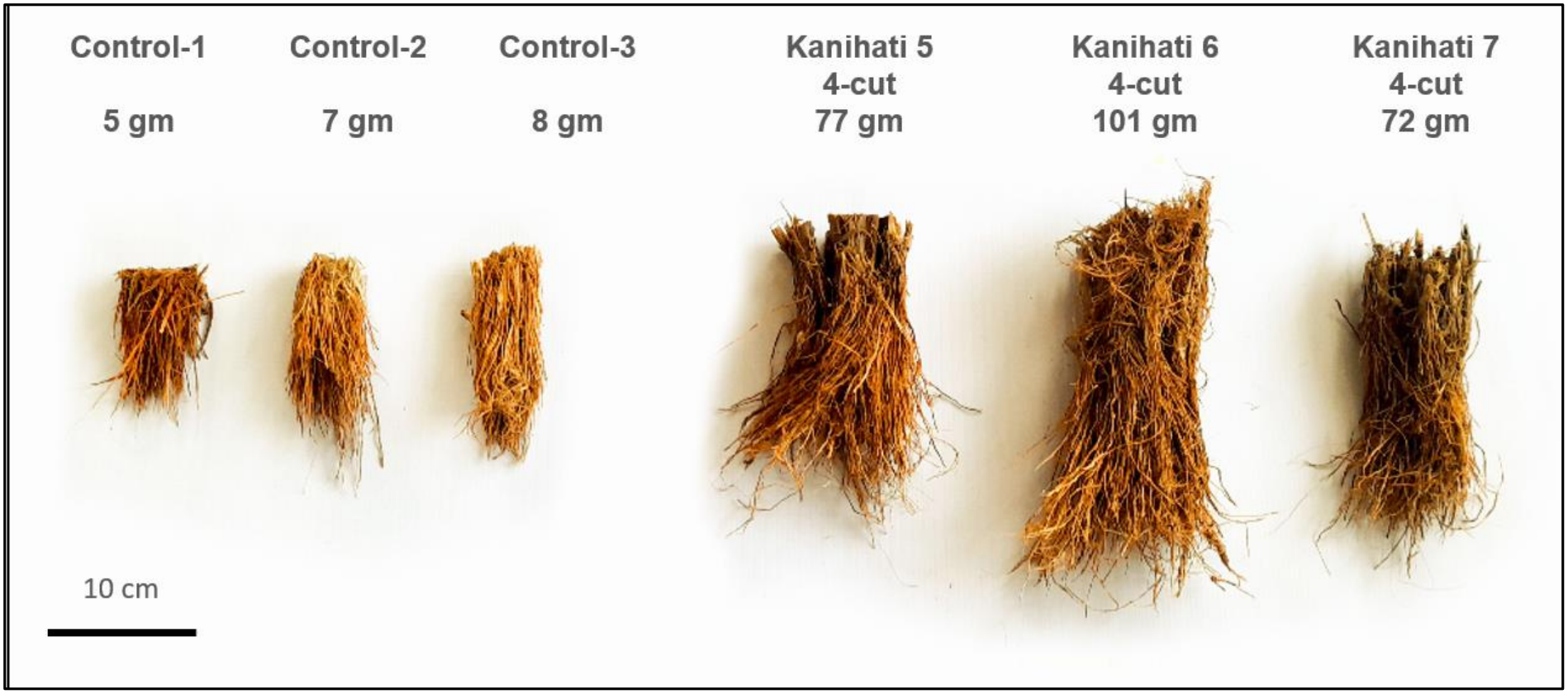
Root Size and Weight Difference among Control and Multi-Harvest Varieties.

### 3.3 Shade tolerance (Chhayabrihi)

Unexpectedly, many Panchabrihi genotypes also exhibit shade tolerance. Under 50% shade cloth, conventional varieties lose 40–60% yield, whereas Panchabrihi genotypes lose only 15–25%. Under solar panels (agrivoltaics), Panchabrihi genotypes produce 60–70% of open-field yield compared with 30–40% for conventional varieties. This subset, termed Chhayabrihi (shade rice), co-segregates with ratoon competence, suggesting a shared physiological basis in delayed senescence, efficient carbohydrate remobilisation, and maintenance of photosynthetic competence under low light. A genotype able to survive the low-light Aman season as a ratoon is pre-adapted to shade, offering dual land use for food and electricity under solar panels.

### 3.4 Root persistence and soil carbon sequestration

Unlike conventional rice roots that senesce after a single harvest, Panchabrihi roots remain alive for 12 months across five harvests. Root biomass at 0–30 cm after 12 months of Panchabrihi is 2.3× higher than after conventional rice with three tillages. Soil organic carbon at 0–15 cm increased by 0.4–0.6% over 12 months in Panchabrihi plots, compared with a decrease of 0.1–0.2% in conventional plots. By eliminating two puddling and flooding cycles per year, Panchabrihi also reduces annual methane emissions by an estimated 30–40%, consistent with and extending the 15% reduction estimated for two-harvest ratooning by Yu et al. (2026).

### 3.5 Preliminary disease resistance

During blast outbreaks in neighbouring fields, Panchabrihi plots remained unaffected. Although preliminary, this observation suggests that persistent, vigorous genotypes with diverse genetic backgrounds may exhibit quantitative resistance to blast; further replicated trials are warranted.

### 3.6 Whole-genome sequencing deposits for flagship Panchabrihi varieties

To facilitate independent genomic verification, marker-assisted selection, and international research collaboration on perennialoid rice architecture, whole-genome DNA sequencing was completed for three elite multi-harvest Panchabrihi varieties selected from the Kanihati breeding population: Kanihati 6 (K6), Kanihati 11 (K11), and Kanihati 14 (K14). Publicly accessible BioSample records have been registered with the NCBI BioSample database (Table 2). Together, these three sequenced accessions capture core genomic variation underlying sustained axillary bud regeneration, high tillering derived from Kanihati field outliers, and multi-season stubble persistence across Boro, Aus, and Aman cycles.

**Table 2.**
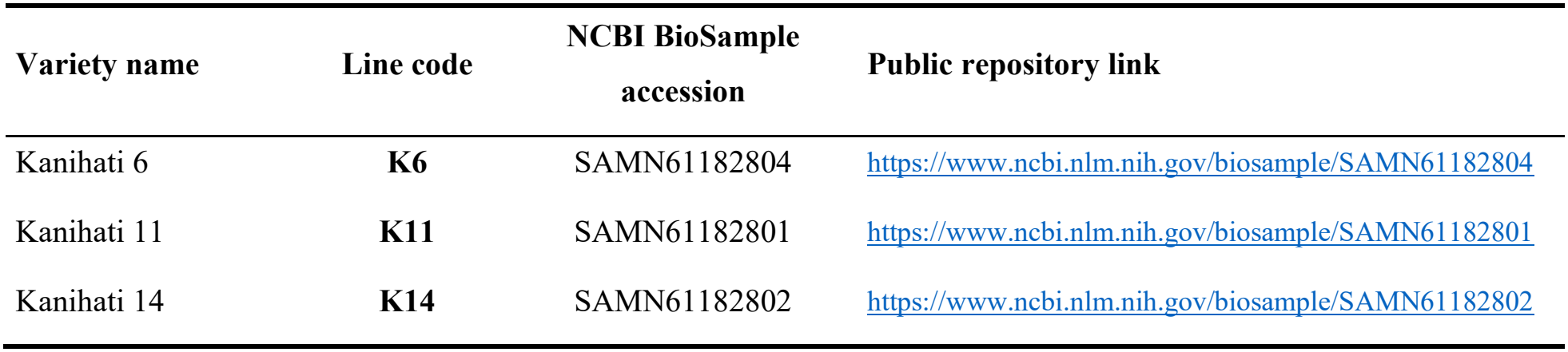
Publicly deposited NCBI BioSample records for whole-genome DNA sequenced multi-harvest Panchabrihi rice varieties developed in Kanihati, Bangladesh.

| **Variety name** | **Line code** | **NCBI BioSample accession** | **Public repository link** |
|---|---|---|---|
| Kanihati 6 | **K6** | SAMN61182804 | https://www.ncbi.nlm.nih.gov/biosample/SAMN61182804 |
| Kanihati 11 | **K11** | SAMN61182801 | https://www.ncbi.nlm.nih.gov/biosample/SAMN61182801 |
| Kanihati 14 | **K14** | SAMN61182802 | https://www.ncbi.nlm.nih.gov/biosample/SAMN61182802 |

**Figure 5:**
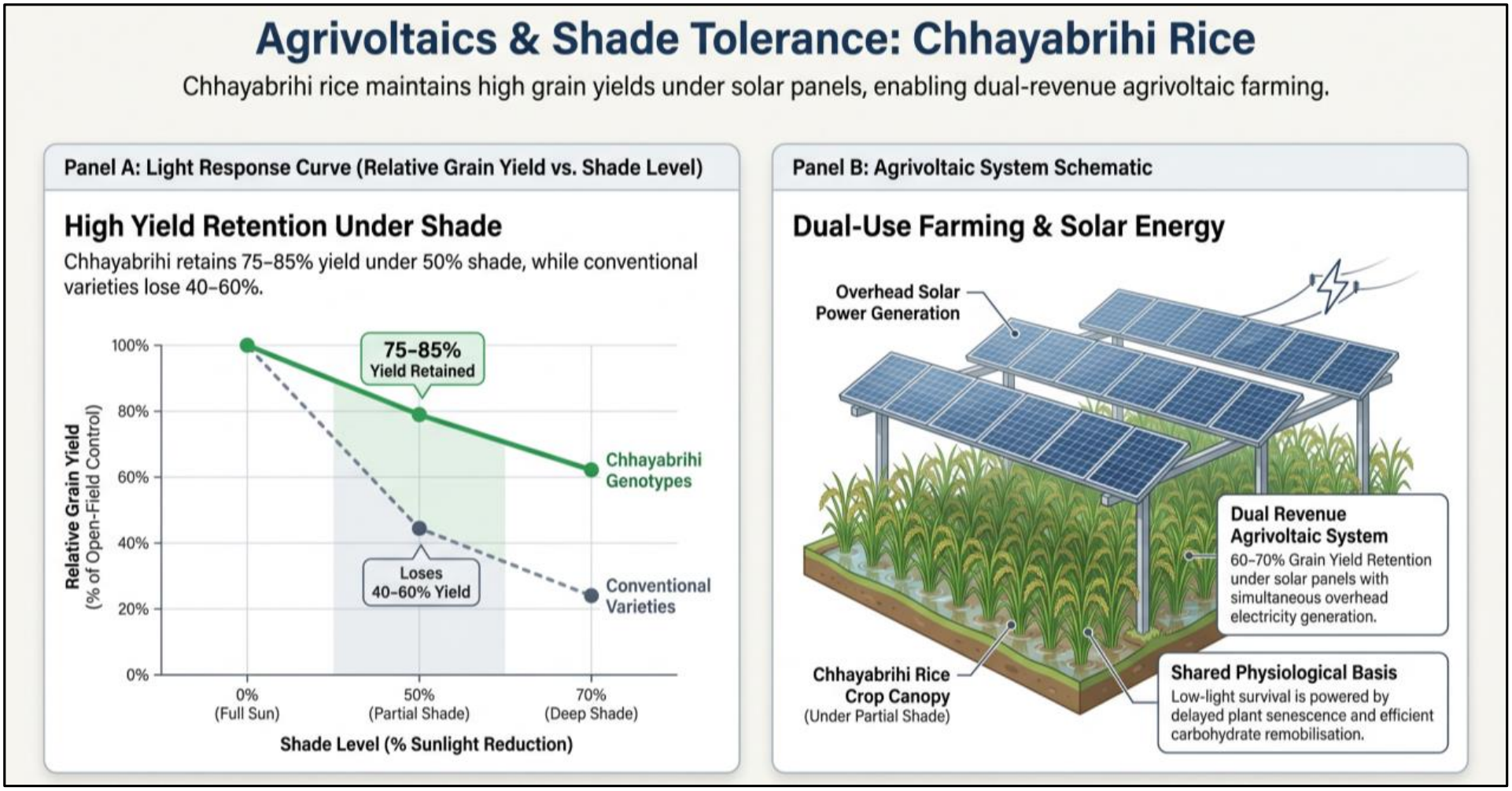
Shade Tolerance (Chhayabrihi) and Agrivoltaic System Performance.

## 4. DISCUSSION

### 4.1 A new breeding paradigm: perennialoid rice

The first Green Revolution bred for annuality; the second must breed for perenniality. Wild *Oryza* species are perennial, whereas domestication selected for synchronous flowering, senescence, and annuality to simplify management. Panchabrihi restores perennialoid behaviour to annual rice — not as a true rhizomatous perennial like *Oryza longistaminata*, but as a plant that behaves as a perennial for one year across five harvests through stubble persistence. Shade tolerance and carbon sequestration are not separate traits; they are pleiotropic consequences of perennialoid architecture sharing delayed senescence and carbohydrate remobilisation. Introgressing Panchabrihi genetics into elite backgrounds (e.g., BRRI dhan100) could create perennialoid versions of Bangladesh’s highest-yielding varieties, while agrivoltaic deployment of Chhayabrihi and verified soil carbon credits could expand farmer revenue beyond grain yield.

### 4.2 User-led innovation and field-scale transgressive segregation as a breeding engine

A defining lesson of the Kanihati programme is the synergy between formal genetics and user-led innovation in the tradition of Eric von Hippel (1988, 2005) and Bangladesh’s Haridhan. Institutional breeding typically operates with relatively small F_2_ nurseries inside controlled experiment stations. By contrast, scanning a 4 km^2^ mosaic of farmers’ fields in Kanihati exposed the breeding programme to an effectively vast population experiencing real-world soil heterogeneity, variable water regimes, and fluctuating solar radiation. Presumptive transgressive segregates emerging spontaneously in such landscapes capture extreme combinations of tillering density and post-harvest ratooning competence that would be statistically unlikely to appear in a small, uniform station plot. By rescuing these high-tillering outliers and feeding them directly into serial crossing cycles, Panchabrihi demonstrates how participatory, farmer-embedded discovery can systematically complement and accelerate scientific crop improvement.

**Figure 6:**
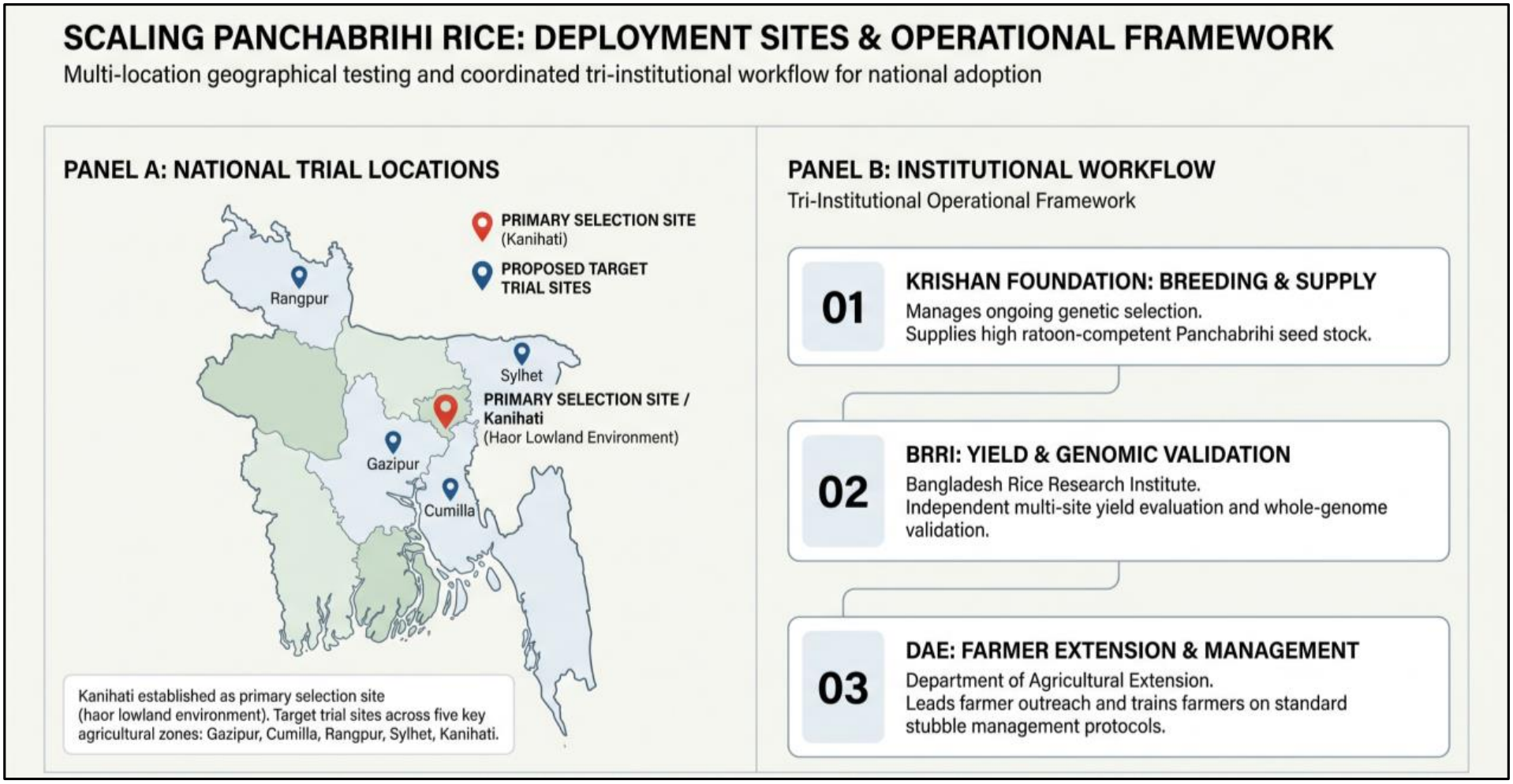
Kanihati Selection Environment Map & Multi-Location Trial Pipeline.

### 4.3 Limitations and institutional challenges

This preprint is based on farmer-managed trials in Kanihati with limited replication; independent, multi-location trials are urgently needed. To date, national institutional engagement has been limited, reflecting institutional canalisation around single-harvest annual ideotypes. However, the global validation of rice ratooning by Yu et al. (2026) removes the epistemic barrier to formal evaluation. We propose joint multi-location trials across Kanihati, Gazipur, Cumilla, Rangpur, and Sylhet, with BRRI conducting independent yield measurements, DAE delivering stubble-management extension, and collaborative genomic analysis of all fifty genotypes — anchored by the already sequenced reference varieties K6, K11, and K14.

### 4.4 Conclusion

Through serial cycles of crossing and selection in Kanihati — enriched by high-tillering farmer-field outliers and guided by user-led innovation principles — we have produced fifty high ratoon-competent, multi-harvest rice genotypes (Panchabrihi) yielding 16–19 t ha^−1^ from a single planting across five harvests, with many exhibiting shade tolerance (Chhayabrihi) and enhanced soil carbon sequestration via persistent root systems. With whole-genome sequences of Kanihati 6 (SAMN61182804), Kanihati 11 (SAMN61182801), and Kanihati 14 (SAMN61182802) now publicly available in NCBI BioSample, the genetic foundation is open for global study. From Nera Dhan and Haridhan to Panchabrihi, from folk phenotype to sequenced genomic architecture, and from IRRI to Kanihati to *PNAS*, the proof of concept is complete; the remaining challenge is institutional adoption.

## DECLARATIONS

### Data availability

Whole-genome DNA sequence records for the three flagship multi-harvest Panchabrihi rice varieties are publicly available in the NCBI BioSample database under accession numbers: **Kanihati 6 (K6):** SAMN61182804; **Kanihati 11 (K11):** SAMN61182801; and **Kanihati 14 (K14):** SAMN61182802.

## Acknowledgements

We thank the farmers of Kanihati, especially the caretakers of the trial plots and those who helped identify high-tillering outliers across the 4 km^2^ survey area, for twenty years of partnership. We thank Gurdev Singh Khush for fifteen years of mentorship at IRRI and for his *PNAS* validation of ratooning. We acknowledge the intellectual inspiration of Eric von Hippel’s work on user-led innovation and Bangladesh’s farmer-breeder Haripada Kapali, developer of Haridhan. We thank the Krishan Foundation for funding.

## REFERENCES

1. Yu, et al. (2026). Unlocking the potential of rice ratooning for sustainable global rice supply. Proceedings of the National Academy of Sciences (PNAS), 123(50), e2630328123. Co-author: Gurdev Singh Khush.

2. Khush, G. S. (1996). World Food Prize: IR36 and IR64.

3. Chaudhury, A., et al. (2021–2026). Panchabrihi trials, Kanihati field data.

4. von Hippel, E. (1988). The Sources of Innovation. Oxford University Press, New York.

5. von Hippel, E. (2005). Democratizing Innovation. MIT Press, Cambridge, MA.

6. NCBI BioSample Database. Kanihati 6 (K6), Accession SAMN61182804; Kanihati 11 (K11), Accession SAMN61182801; Kanihati 14 (K14), Accession SAMN61182802. National Center for Biotechnology Information.

